# CycloLM: A Cyclic Peptide Language Model for Sequence Generation and Optimization

**DOI:** 10.64898/2026.12.20.775403

**Authors:** Jingwen Zhao, Ning Zhi, Yichao Liu, Peng Gao, Tsung-Jen Liao

## Abstract

Cyclic peptides are an increasingly important class of therapeutics, but computational design tools have relied mainly on structural inputs, limiting the sequence-based generation and optimization. Here, we introduced CycloLM, a transformer-based cyclic peptide language model trained via masked language modeling on CPSea, a dataset of 2.71 million cyclic peptide sequences spanning three cyclization topologies of mainchain, disulfide, and isopeptide. CycloLM’s pseudo-log-likelihood (PLL) was sensitive to residue order and composition, and higher PLL was associated with lower potential energy of modeled structures. We used CycloLM to optimize two peptides, an HIV integrase inhibitor and upain-1, and some candidates had lower modeled potential energy than the wild type. CycloLM provides a sequence-only foundation for cyclic peptide representation, generation, and optimization.

**Availability:** The source code, trained model weights and example scripts are available at https://github.com/TJLiao/CycloLM and https://doi.org/10.5281/zenodo.25275237.

## INTRODUCTION

Cyclic peptide-based drugs have been rapidly developed over the last two decades due to their higher binding affinity, lower metabolic toxicity, and better stability than linear peptides [1]. Among all the U.S. FDA- and EMA-approved peptide drugs, two-thirds are in the cyclic form, reflecting their growing importance in the modern pharmaceutical industry [2]. However, most approved cyclic peptide drugs still originate either directly from natural cyclic peptides such as salmon calcitonin and eptifibatide [3, 4], or by cyclizing natural linear peptides such as bremelanotide and setmelanotide [5, 6]. In 2026, the FDA approved two oral cyclic peptides, icotrokinra (the first oral IL-23 receptor inhibitor) [7] and enlicitide (the first oral PCSK9 inhibitor) [8]; however, there remains no fully AI-generated cyclic peptide approved by the FDA [9]. Nevertheless, computational and AI-driven strategies have increasingly demonstrated experimental success in generating high-affinity cyclic peptide candidates [10], motivating continued development of computational tools for cyclic peptide design to accelerate the discovery of future cyclic peptide drug candidates.

Current AI tools for cyclic peptide design mostly rely on structure. For example, AfCycDesign uses AlphaFold2 to predict and redesign cyclic peptide structures [11]. Similarly, RFpeptides uses diffusion-based sampling to generate cyclic peptide backbones [12], and ProteinMPNN then assigns sequences to these backbones [13]. Both AfCycDesign and RFpeptides use a cyclic offset that treats the first and last residues as adjacent, circumventing the need for large-scale experimental training data [11]. This is probably due to the small existing cyclic peptide databases (3,120 entries in Cyclic Peptide Databank and 8,744 entries in CyclicPepedia [14]), making it difficult to learn from real data, and this scarcity extends to sequence-level data as well. The recently published cyclic peptide dataset, CPSea [15], provides 2.71 million cyclic peptide-receptor complexes, which were curated from the AlphaFold Database [16]. This yields a large-scale sequence dataset with explicit cyclization labels, opening new possibilities for training a cyclic-peptide-specific sequence model.

Here, we introduced CycloLM, a cyclic-peptide-specific language model trained on canonical amino acid sequences that covers three major cyclization topologies: mainchain (MC), disulfide bond (SS), and isopeptide (IP). CycloLM is a transformer encoder trained via masked language modeling (MLM) on CPSea for training and validation; CPSea_PDB [15], CPSet [17] and CyclicPepedia [14] were held out as independent test sets to evaluate generalization. We showed that CycloLM’s cyclization-conditioned embeddings separate by cyclization type. Moreover, the pseudo-log-likelihood (PLL) of CycloLM was sensitive to residue order and composition, and higher PLL was associated with lower potential energy of structures modeled by MuCO [18]. Two cases, an HIV integrase inhibitor and upain-1 peptides, were optimized by CycloLM, and some candidates performed lower modeled potential energy than the wild type.

CycloLM fills a gap in the cyclic peptide computational toolchain. It is a language model that learns directly from sequence, jointly covering all three cyclization types. This makes it a general-purpose feature extractor. It also supports sequence generation and optimization of selected positions without requiring a target protein structure. As cyclic peptide drug development moves toward de novo design, we expect CycloLM to serve as a foundation for future representation-based screening tools, optimization methods, and next-generation generative models for cyclic peptide design.

## RESULTS

### Cyclization-Aware Sequence Representation Learning

CycloLM is a transformer encoder trained with MLM on cyclic peptides of 5 to 16 amino acids from the CPSea database (Fig. 1A). The model was trained for 150 epochs using the warmup–stable–decay (WSD) learning rate schedule. Training and validation loss decreased smoothly throughout training, with validation loss closely tracking training loss and no divergence indicative of overfitting (Fig. S1). Loss measures the model’s per-token prediction error, and accuracy is the fraction of masked positions predicted correctly. The best validation loss was 2.47, and the masked-residue accuracy reached 23.8%, which is about 5 times the 5% expected by chance among the 20 canonical amino acids.

**Figure 1.**
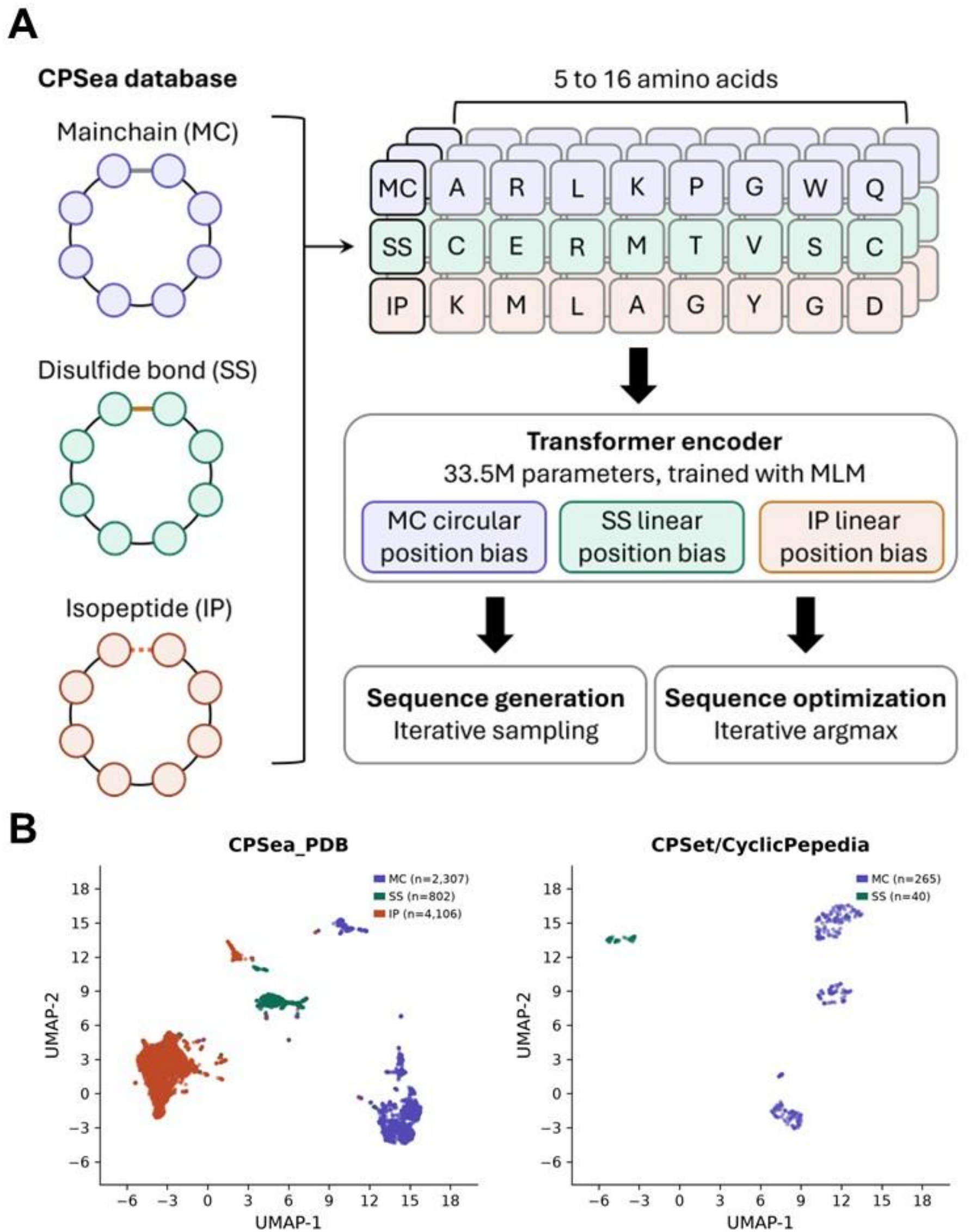
Overview of CycloLM and cyclization-conditioned embeddings. (A) CycloLM is a 33.5M-parameter transformer encoder trained with masked language modeling on CPSea. Each input carries a cyclization-type token: mainchain (MC), disulfide bond (SS), or isopeptide (IP). The model supports sequence generation by iterative sampling and sequence optimization by iterative argmax. (B) UMAP of CycloLM embeddings computed with the true cyclization type as input for Test 1 (CPSea_PDB, left) and Test 2 (CPSet and CyclicPepedia, right).

CycloLM’s embeddings can form distinct clusters for MC, SS, and IP sequences in uniform manifold approximation and projection (UMAP) (Fig. 1B). To assess whether this separation could be achieved by general-purpose protein language models (PLMs), we visualized the embeddings of ESM-2 [19] and PepBERT [20] using the same UMAP procedure (Fig. S2). In both Test 1 and Test 2, ESM-2 and PepBERT separated SS from the other types; however, in Test 1, neither resolved MC from IP. This is likely because SS sequences consistently feature cysteine that the general-purpose PLMs can plausibly detect. By contrast, CycloLM’s embeddings were computed with the true cyclization type as the conditioning input, so its representation reflects this input while the general-purpose PLMs do not resolve the MC-IP distinction.

### CycloLM Sequence Likelihood Reflects Residue Composition and Order

CycloLM can be used to evaluate the cyclic peptide sequence patterns via pseudo-log-likelihood (PLL), which measures the likelihood of a sequence under the model. To assess the contribution of residue composition and order, we compared each original sequence with the shuffled sequence (keep the composition of the original and change only the order) and the random sequence (keep the same length but randomly select the residues from the 20 amino acids). The difference between original and shuffled sequences reflects the order effect, and the difference between shuffled and random sequences reflects the composition effect.

In Test 1, the PLL per AA decreased from original to shuffled to random sequences for all three cyclization types, suggesting CycloLM learned the sequence order and composition (Fig. 2A). Composition accounted for larger gap between original and random sequences than the order (Fig. 2C). Increasing the number of point mutations from the original sequences lowered PLL monotonically toward the random level (Fig. S3).

**Figure 2.**
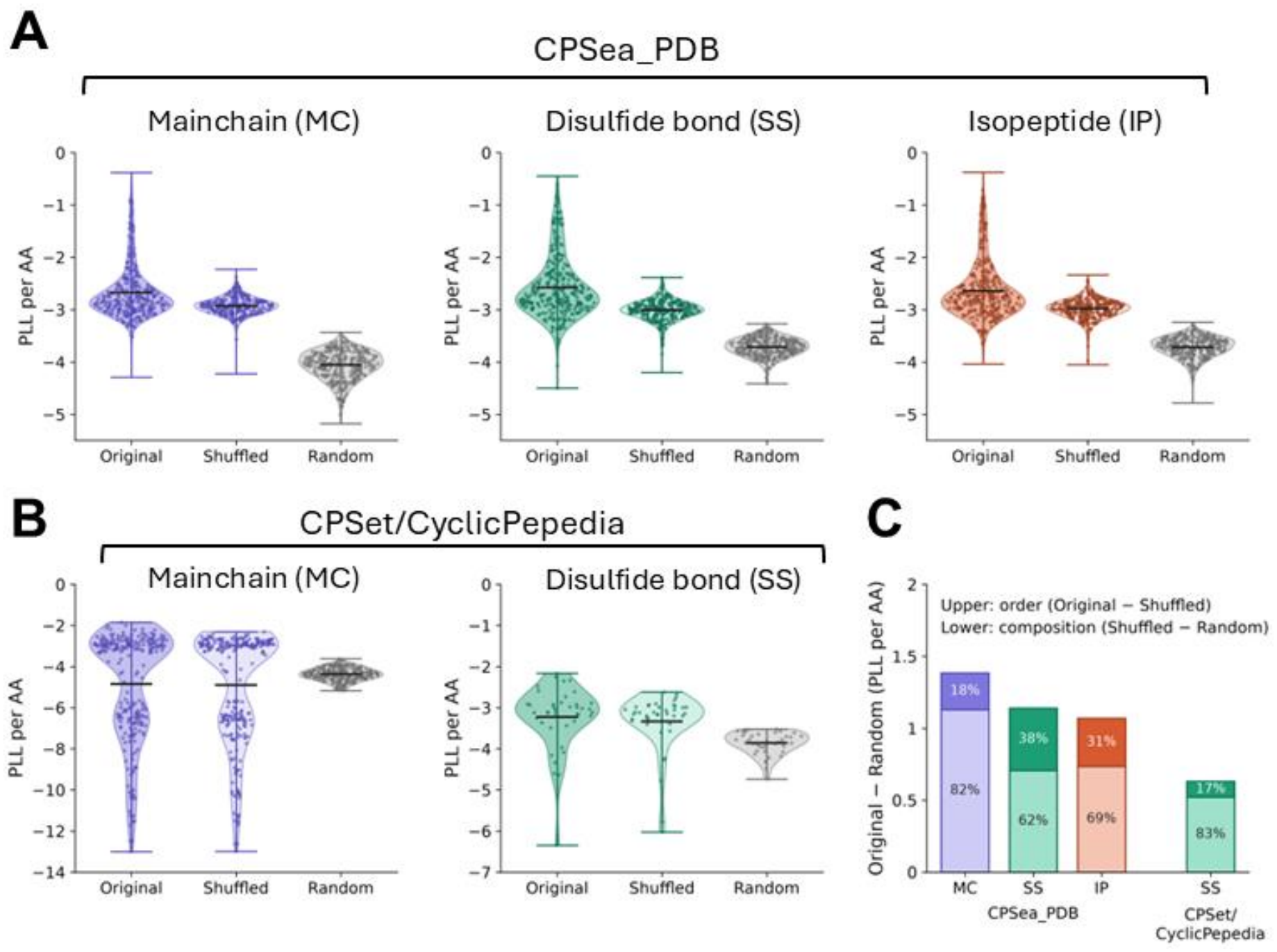
CycloLM’s PLL is sensitive to residue order and composition. PLL per amino acid is shown for original, shuffled, and random sequences for MC, SS, and IP in (A) Test 1 (CPSea_PDB) and for MC and SS in (B) Test 2 (CPSet/CyclicPepedia). Shuffled sequences keep the composition of the original; random sequences keep the length but draw each residue from the 20 canonical amino acids. The three horizontal lines mark the maximum (upper), mean (middle), and minimum (lower) values. (C) The gap between original and random sequences is split into an order part (original - shuffled, upper) and a composition part (shuffled - random, lower). Percentages show the share of the gap. Test 2 MC is not shown because the mean PLL per amino acid of its original sequences was lower than that of random sequences.

In Test 2, even though SS sequences showed the same pattern as Test 1, the MC sequences behaved differently (Fig. 2B). One sequence AAAP was excluded from the 265 MC due to the lack of shuffled variant. Therefore, of the 264 MC sequences, 108 (41%) had a PLL per AA lower than their random counterparts. As a result, the mean PLL of the original MC sequences was lower than the random sequences, and shuffling only changed the PLL slightly. These poor scores might be due to the unfamiliar sequences to CycloLM.

### CycloLM Sequence Likelihood Is Associated with Conformational Energy

Structural plausibility of the CycloLM-generated MC, SS, and IP sequences was evaluated using MuCO [18], which modeled the ring structures and automatically inferred each structure’s cyclization type. For each of MC, SS, and IP, we used CycloLM to generate 100 sequences for each length from 5 to 16 amino acids, yielding 1,200 sequences per type. MuCO modeled 10 structures per sequence, and a structure was considered successful by matching the correct cyclization type and satisfied the potential energy threshold (Table S1). As a control, we built 1,200 random sequences per type with the same lengths and modeled them following the same MuCO procedure. MC and IP had higher modeling success rates than SS. This is a limitation of MuCO consistent with its own reported benchmarks [18].

Random sequences spanned a wider range of PLL per amino acid than CycloLM-generated sequences, and the potential energy decreased as PLL increased in all three cyclization types (Fig. 3). CycloLM-generated sequences were more concentrated at higher PLL and had lower potential energy than random sequences. Notably, the generated sequences also had lower potential energy than random sequences at similar PLL. These results suggest that PLL is associated with a trend toward lower potential energy, and the CycloLM-generated sequences may form more stable conformations than random sequences.

**Figure 3.**
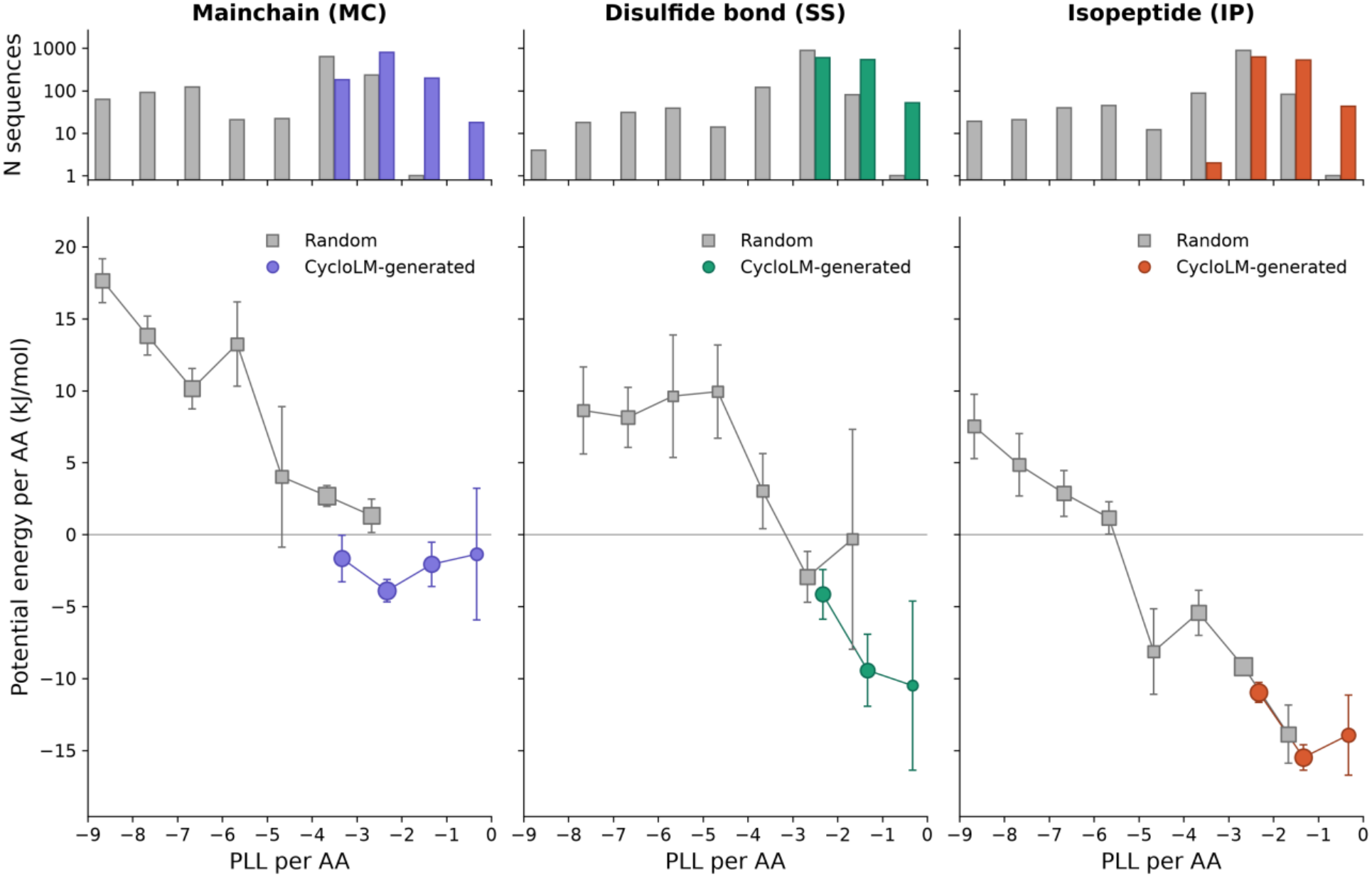
Higher PLL is associated with lower modeled potential energy. CycloLM-generated and random sequences were modeled with MuCO for MC, SS, and IP (1,200 sequences per type and group, lengths 5 to 16 AA). The upper row showed the number of sequences in each PLL per AA bin, and the lower row showed the mean potential energy per AA of the sequences in each bin. The error bars represented the standard error of the mean (SEM). Marker size scaled with the number of sequences in the bin. The energy of each sequence was averaged over its successfully modeled structures.

### CycloLM optimizes HIV integrase inhibitor and Upain-1 toward Lower Energy

We chose two known cyclic peptides to test whether CycloLM can optimize the sequences toward lower conformational energy. The HIV integrase inhibitor (PDB: 3AVB) with peptide sequence SLKIDNLD was selected as the MC case (Fig. 4A) [21]; by contrast, upain-1 (PDB: 2NWN) with peptide sequence CSWRGLENHRMC was selected as the SS case (Fig. 5A) [22]. We fixed the residues that contact the target to avoid disrupting the interactions. The free positions were then optimized by iterative conditional modes with CycloLM. Starting from the WT, 2,000 optimization runs with random update orders converged to 7 sequences for the HIV integrase inhibitor and 3 for upain-1. We modeled all the optimized sequences with MuCO and compared their potential energy per AA with the WTs (Table 1). For the HIV integrase inhibitor, 2 sequences had lower energy than the WT, and the best was IFKIDNYR (the underlines indicated the optimized residues). For upain-1, only CRWRGYENHLDC had lower energy than the WT. Notably, IFKIDNYR and CRWRGYENHLDC were only reached in 71 and 36 of the 2,000 runs; however, the most frequent sequences, LLKIDNAK (764) and CLWRGTENHPLC (1,936), had higher energy than the WT. This suggested the sequences reached most often were not the lowest in energy.

**Figure 4.**
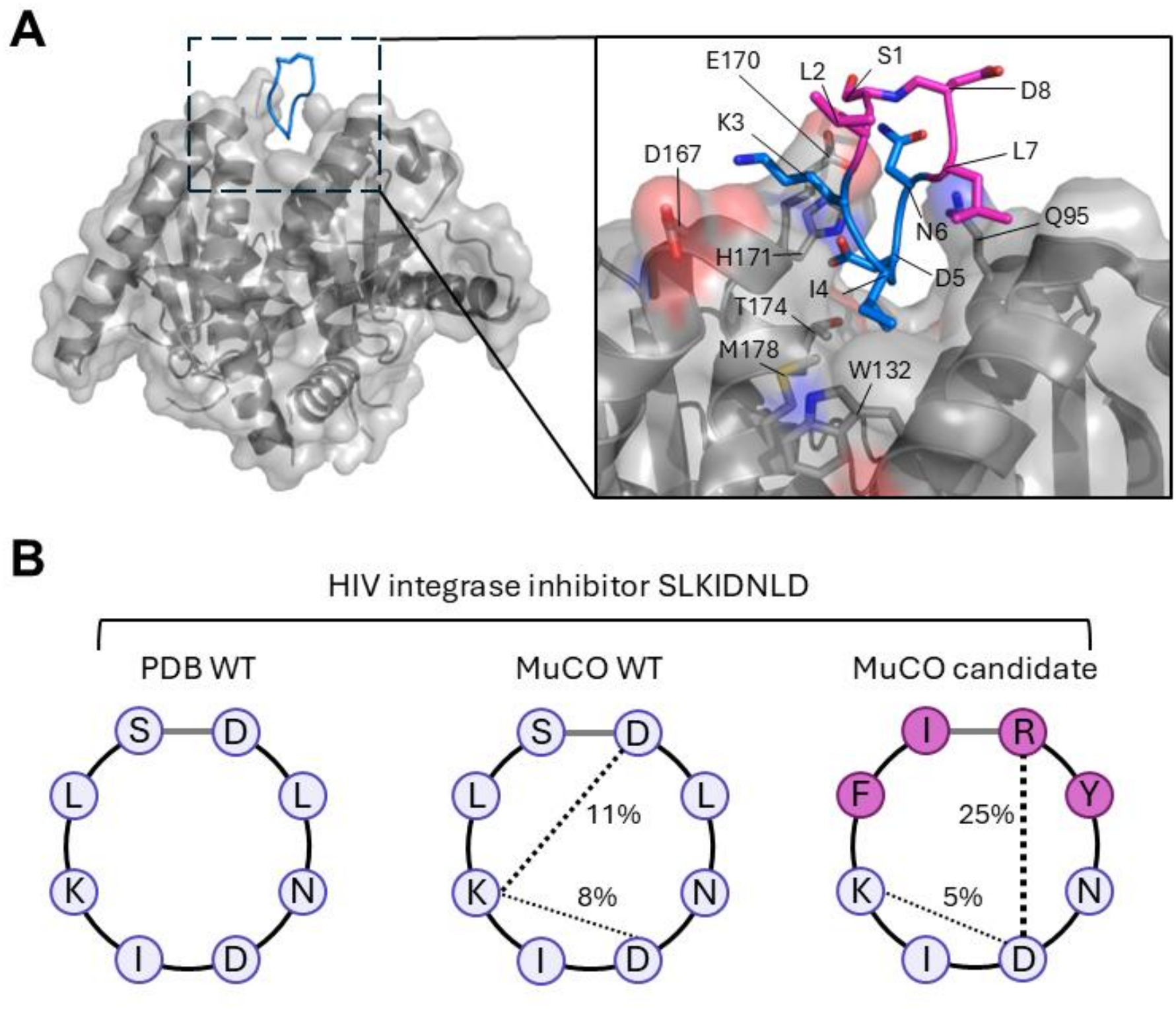
CycloLM optimized the HIV integrase inhibitor. (A) Crystal structure of the cyclic peptide SLKIDNLD (blue) bound to the HIV integrase (gray) (PDB: 3AVB). The inset detailed the peptide-protein interactions. Peptide residues without interactions were colored magenta. (B) Cyclic diagrams of the peptide in the crystal structure (PDB WT), the MuCO-modeled WT, and the lowest-energy candidate IFKIDNYR. The gray line is the head-tail mainchain bond. The magenta circles marked the optimized residues. The dotted lines indicated the intramolecular salt bridges, labeled with the occurrence percentage of MuCO-modeled structures, and the line width scaled the percentage. The crystal structure has no intramolecular salt bridge.

**Figure 5.**
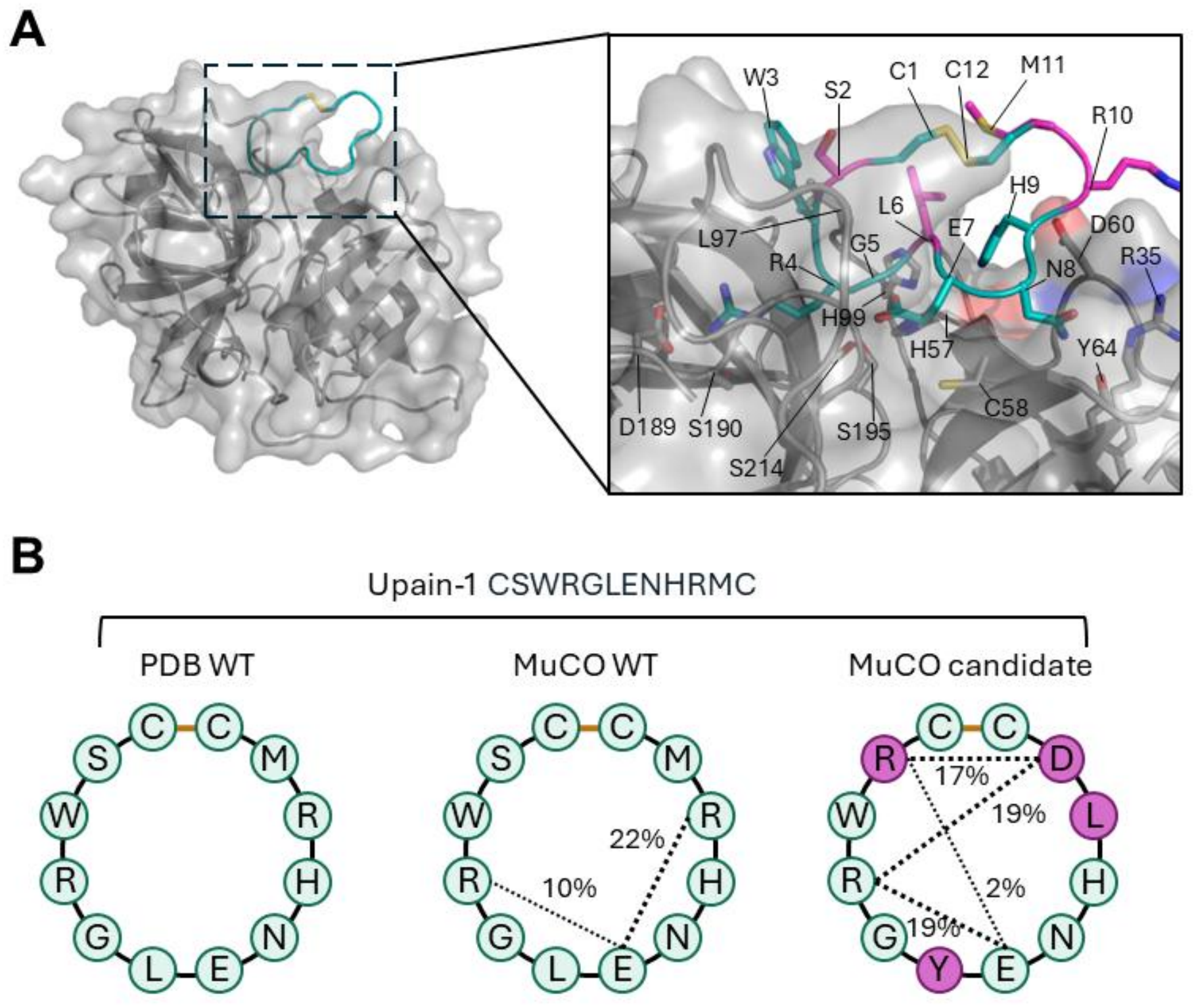
CycloLM optimized upain-1. (A) Crystal structure of upain-1 CSWRGLENHRMC (green) bound to urokinase-type plasminogen activator (gray) (PDB: 2NWN). The focused view showed the interactions of peptide-protein complex. Peptide residues not involved in the interactions were colored magenta. (B) Cyclic diagrams of the peptide in the crystal structure (PDB WT), the MuCO-modeled WT, and the lowest-energy candidate CRWRGYENHLDC. The orange line is the Cys-Cys disulfide bond. The magenta circles marked the optimized residues, and the dotted lines indicated the salt bridges. The occurrence percentages of MuCO-modeled structures were labeled and scaled the line width. The crystal structure has no intramolecular salt bridge.

**Table 1.** CycloLM-optimized sequences of the HIV integrase inhibitor and upain-1.

| **HIV integrase inhibitor** |  |  |  |  |
| Sequences | ICM seeds<br>(of 2,000) | PLL/AA | N success<br>(of 100) | Energy/AA (kJ/mol)<br>mean ± SD |
|---|---|---|---|---|
| SLKIDNLD (WT) | - | -2.42 | 97 | -3.72 ± 6.49 |
| IFKIDNYR | 71 | -1.63 | 93 | -20.57 ± 5.07 |
| EGKIDNIK | 160 | -2.04 | 99 | -7.67 ± 6.49 |
| KYKIDNIE | 471 | -2.12 | 98 | -3.14 ± 6.98 |
| LGKIDNVK | 39 | -1.74 | 99 | -0.28 ± 5.05 |
| LLKIDNAK | 764 | -1.76 | 98 | 0.12 ± 4.78 |
| PYKIDNLN | 224 | -2.74 | 97 | 0.25 ± 4.55 |
| YLKIDNAS | 271 | -1.59 | 99 | 4.87 ± 4.22 |
| **Upain-1** |  |  |  |  |
| Sequences | ICM seeds<br>(of 2,000) | PLL/AA | N success<br>(of 5,000) | Energy/AA (kJ/mol)<br>mean ± SD |
| CSWRGLENHRMC (WT) | - | -2.66 | 50 | -32.82 ± 4.74 |
| CRWRGYENHLDC | 36 | -2.04 | 54 | -40.58 ± 6.53 |
| CLWRGTENHPLC | 1,936 | -2.32 | 50 | -13.85 ± 4.40 |
| CVWRGPENHYAC | 28 | -2.07 | 60 | -12.60 ± 4.04 |

Shaded entries: sequences with lower mean energy than the wild type (WT).
ICM seeds: number of the 2,000 optimization runs that converged to the sequence.
N success: number of successfully modeled structures by MuCO
PLL/AA: pseudo-log-likelihood per amino acid.
Energy/AA: potential energy per amino acid over the successfully modeled structures.
SD: standard deviation; underline: optimized residues

We also noticed that the optimized sequences with charged residues at the optimized positions usually had lower conformational energies than those without. Therefore, we examined whether the lower energy of the optimized sequences is associated with interactions inside the peptide. For the HIV integrase inhibitor, the WT sequence SLKIDNLD formed K3–D8 (11% of structures) and K3–D5 (8%) in the MuCO models (Fig. 4B); in the best optimized sequence IFKIDNYR, K3–D8 was replaced by D5–R8 (25%, more often), and K3–D5 (5%) remained. For upain-1, the WT sequence CSWRGLENHRMC formed E7–R10 (22%) and R4–E7 (10%) (Fig. 5B); the best optimized sequence CRWRGYENHLDC formed R4–E7 (19%), R4–D11 (19%), R2–D11 (17%), and R2–E7 (2%), so the number of salt bridges increased from 2 to 4. Statistical analysis suggested that structures with a salt bridge had lower energy than those without, and the two lowest-energy candidates remained lower in energy than WT whether or not a salt bridge was present (Table S2). However, neither crystal structure contains an intramolecular salt bridge, which suggested the conformation of the bound peptide differed from the unbound peptide. CycloLM therefore optimized the sequences toward lower energy in the unbound state, but how the optimized residues influence the bound state is unknown.

## DISCUSSION

We proposed a cyclic peptide language model, CycloLM, which was trained on the largest available cyclic peptide dataset, CPSea. CycloLM’s embeddings, conditioned on cyclization type, separated MC, SS, and IP sequences. Its PLL scores were sensitive to residue order and composition, and PLL was also associated with the potential energy of MuCO-modeled structures. We used CycloLM to optimize the free positions of the HIV integrase inhibitor and upain-1 peptides, and some candidates for both targets had lower modeled potential energy than the wild type. These results supported CycloLM as a language model that learns cyclic peptide sequences and can guide their optimization.

In each cyclization type, sequences with higher PLL tended to have lower potential energy. Together with the order sensitivity, this suggests that PLL reflects how residues are arranged along the ring and not only which residues are present. Importantly, PLL is not an energy predictor, and it should be compared only among sequences of the same cyclization type.

Not every optimized sequence had lower potential energy than the wild type. For the HIV integrase inhibitor, 2 of the 7 candidates had lower energy, and 1 of 3 for upain-1. This is expected because the optimization only maximized the conditional probability but did not consider the MuCO energy. The optimized sequences required additional validation such as the structure and energy check by MuCO. Notably, the lowest-energy candidate of each target formed internal salt bridges more often than the wild type, and structures with a salt bridge had lower energy than those without one. While salt bridges may contribute to the lower energy, they may not fully explain it.

Sequence generation and optimization procedures used in this study are not the only options in CycloLM. Here, we used a temperature of 1 for generation and 0 for optimization to demonstrate what CycloLM can do. For optimization, users can start from randomly chosen residues or from samples drawn at a higher temperature, and then lower the temperature to 0 until the sequence converges. These approaches can yield more candidates than greedy optimization. For generation, users can raise the temperature to obtain more diverse sequences. Both generation and optimization can also use single-pass decoding, which predicts all masked positions at once and treats them independently. This is faster but ignores dependencies between positions.

CycloLM has several limitations, and some came from the training dataset, CPSea. CPSea is curated from AlphaFold database and may not reflect the natural cyclic peptides’ formation and distribution. Our model was trained on the 20 canonical AA, 3 cyclization topologies, and sequences of 5-16 AA. In all three topologies, the cyclization occurred between the head and tail residues, and IP sequences followed only the Lys-Asp topology. SS and IP therefore require fixed head and tail residues, so CycloLM cannot handle the extra residues beyond the cyclization sites. Moreover, the model does not support non-canonical residues, mixed or multi-site cyclization. The optimization also considers only the peptide itself and cannot take a target protein into account. We did not demonstrate optimization for IP due to the lack of a suitable case.

Current cyclic peptide language models include PeptideCLM [23] and PepThink-R1 [24], both of which use SMILES representation and can encode chemical modifications, unnatural, and non-canonical AA beyond CycloLM’s vocabulary. As a chemical language model (CLM), PeptideCLM was pretrained from scratch via masked language modeling and can predict membrane diffusion of cyclic peptides. By contrast, PepThink-R1 represents a different strategy. It fine-tuned an existing general-purpose chemical LLM to perform property-guided optimization and generate cyclic peptides with enhanced pharmacological properties. Unlike PeptideCLM and PepThink-R1, CycloLM uses an amino-acid sequence representation and generates cyclic peptide sequences with a specified cyclization type. CycloLM also optimizes sequences using its own conditional probabilities, without fine-tuning for a specific property.

CycloLM is a cyclic peptide specific language model that filled a gap left by general-purpose PLM and SMILES-based CLM. CycloLM’s sequence representations and likelihoods provide a foundation for downstream applications, including sequence optimization, representation-based virtual screening, fine-tuning for property-specific tasks, and integration into cyclic peptide design pipelines. As more experimental and computational datasets for cyclic peptides continue to grow, we anticipate that CycloLM will play an increasingly central role in accelerating the discovery of cyclic peptide therapeutics.

## METHODS

### Dataset Preprocessing

CPSea is a large-scale dataset of cyclic peptide-receptor complexes curated from the AlphaFold Database and was used for model training and validation [15]. It comprises 2,714,414 cyclic peptide sequences restricted to the 20 canonical amino acids and ranging 5-16 AA. Sequences span three cyclization types: 862,651 MC (31.8%), 309,967 SS (11.4%), and 1,541,796 IP (56.8%), with cyclization occurring at the head and tail residue in every case. All IP entries adopt a Lys-Asp topology, in which the head-position lysine is capped with an acetyl group (ACE) and the tail-position aspartate with an N-methylamide group (NME). In CPSea, different entries may come from the same predicted protein but carry different cyclic peptide sequences. To keep such entries from spanning the training and validation sets, we split CPSea at the protein level. Identical sequences of the same cyclization type were first removed across the whole dataset, which reduced it from 2,714,414 to 2,623,533 sequences. The 1,621,947 source proteins were then randomly assigned to training (80%; 1,297,558 proteins) or validation (20%; 324,389 proteins) (random seed 42), yielding 2,099,380 (80%) training and 524,153 (20%) validation sequences. Each cyclization type and its length distribution also closely followed the 80/20 ratio.

CPSea_PDB is a PDB-derived subset of CPSea, independent of AlphaFold Database mining, and was used as Test 1. Cyclization type and sequence were determined directly from PDB CONECT records, yielding 12,419 entries (3,934 MC, 1,368 SS, 7,117 IP), all IP entries following the same Lys-Asp topology as CPSea. One entry (3AVN, MC) overlapped with CPSet and was removed, leaving 12,418 entries. Similar to CPSea, the same peptide sequences may occur in different PDB entries, and the overlapped peptide sequences from the same chain describe nearly the same peptide. Therefore, we first grouped the same PDB entry, chain, and cyclization type when their overlapped peptide sequences covered at least 80%. One entry per group was kept at random (random seed 42), leaving 11,112 entries. The identical sequences of the same cyclization type were removed, leaving 7,964 entries. We also removed 749 entries whose sequence already occurred in the CPSea training set (597 entries) or validation set (152 entries). The final Test 1 set contains 7,215 entries (2,307 MC, 802 SS, 4,106 IP).

CPSet is an experimentally derived benchmark with associated binding affinity data and was the first source for Test 2 [17]. Of its 493 entries, 27 were non-amino-acid cyclic peptides, 367 contained non-canonical residues, 10 had multiple cyclization sites, and 1 (PDB 7OUN) had an undetermined cyclization bond (Ala–Cys); all were excluded, leaving 88 entries (23 MC, 64 SS, 1 IP). The single IP entry corresponds to a Ser-Glu topology unlike the Lys-Asp pattern that dominates CPSea. SS peptides with more than one disulfide bond were excluded, the remaining SS peptides were trimmed between the two cysteines, and entries outside 5-16 AA were removed. After removing the duplicates and sequences with identity ≥0.8, 32 sequences (8 MC, 23 SS, 1 IP) remained.

CyclicPepedia is an independently curated cyclic peptide knowledge base and was used as the second source for Test 2 [14]. Of its 8,744 entries, 5,404 sequences passed canonical-amino-acid filtering; among these, cyclization type could not be determined for 4,487 owing to missing bond-position annotation in the source field, and a further 149 were excluded for multiple cyclization sites. The remaining 768 entries (439 MC, 329 SS, 0 IP) were processed as for CPSet, leaving 276 sequences (257 MC, 19 SS). Two SS sequences redundant with CPSet were then removed. Together with CPSet, Test 2 comprised 265 MC and 40 SS for analysis.

### Model Architecture and Training

CycloLM is a transformer encoder-based protein language model for cyclic peptides of 5-16 amino acids. The vocabulary comprises the 20 canonical amino acids, three special tokens ([CLS], [MASK], [PAD]), and three cyclization-type tokens ([MC], [SS], [IP]), for a total vocabulary size of 26. [CLS] marks the start of the sequence and its final-layer representation is available for pooling; [MASK] replaces amino acid positions selected for prediction during MLM training; [PAD] pads the sequences of a batch to the length of the longest sequence in that batch and is excluded from attention and loss computation. Each input sequence is formatted as [CLS] followed by a cyclization-type token and the amino acid sequence. The model reported in this work has 33,510,098 parameters, with hidden dimension 480, 12 layers, 8 attention heads, feed-forward dimension 1,920, and a dropout rate of 0.1. The model is a Pre-LN transformer encoder [25] with GELU activation and an MLM prediction head (linear–GELU–LayerNorm–linear) that projects encoder outputs to per-position logits over the 26-token vocabulary. The model uses no absolute positional encoding. Position information is instead provided by a learned relative-position bias, one scalar per attention head, which is added to the attention logits and shared across layers [26]. Pairs involving [CLS] or the cyclization-type token receive no bias. For MC sequences of n residues, the bias depends only on the circular signed offset (j - i) mod n, folded into [-n/2, n/2]. MC peptides therefore have no preferred starting residue. For SS and IP, whose termini are chemically fixed, the bias depends on the linear signed offset j - i, so the head and tail residues remain distinguishable. Sequence-level representations were obtained by mean-pooling the final-layer hidden states over amino acid token positions only, excluding [CLS], cyclization-type tokens, and padding.

CycloLM was trained following the conditional MLM regime [27]. For each sequence at each iteration, the number of masked positions k was drawn uniformly and ranged from 1 to the length of sequence n, and k positions were chosen uniformly at random. Only amino acid tokens were eligible for masking; [CLS], [PAD], and cyclization-type tokens ([MC], [SS], [IP]) were excluded. Selected positions were replaced entirely with [MASK]. Loss was computed via cross-entropy on masked positions only. For MC sequences, the start residue was additionally drawn uniformly at random each time a sequence was loaded during training; SS and IP sequences were never rotated. Training and validation used the protein-level CPSea split described above. For validation, the rotation and masked positions of every sequence were fixed (seed 42) so that validation loss is comparable across epochs.

The model was trained with AdamW (weight decay 0.01) [28], gradient clipping at 1.0, and a batch size of 512, using mixed-precision (FP16) training. In a reference run with the same model, data, and seed, we trained with a linear warmup (epochs 1–5, learning rate 1×10^−5^ to 1×10^−4^) followed by ReduceLROnPlateau (patience 8 epochs, factor 0.5, peak learning rate 1×10^−4^, minimum 1×10^−6^). After epoch 80, validation loss kept improving by 0.001-0.003 per 10 epochs, so the criterion required to trigger a learning rate reduction was never met within 150 epochs. We therefore adopted a fixed WSD learning rate schedule [29]: linear warmup from 1×10^−5^ to 1×10^−4^ over epochs 1–5, a constant learning rate of 1×10^−4^ over epochs 6–120, and cosine decay to 1×10^−6^ over epochs 121–150, ensuring the learning rate reached its minimum by the end of training. Training ran for a fixed total of 150 epochs without early stopping. Training used random seed 42.

### Embedding Visualization and Cross-Model Comparison

Sequence-level embeddings from CycloLM were compared against two general-purpose protein language models, ESM2 (35M, facebook/esm2_t12_35M_UR50D) [19] and PepBERT (small, UniRef50) [20]. For ESM2 and PepBERT, embeddings were mean-pooled over amino acid token positions only. CPSet and CyclicPepedia with sequence length of 5-16 AA were used. Embeddings from all three models were reduced to two dimensions via UMAP [30] (n_neighbors=15, min_dist=0.1, metric=cosine, random_state=42).

### Perturbation Pseudo-Log-Likelihood (PLL) Computation

For each sequence, every amino acid position is masked one at a time, while all other positions retain their original tokens. The model’s log-probability for the true residue is recorded at each masked position. Each position is masked and scored independently, not jointly; all masked variants of a sequence are batch-forwarded together. PLL is the sum of these recorded log-probabilities across all positions: PLL(x) = ∑_i_ log p(x_i_ | x_− i_) [31]. A higher PLL means the model assigns higher likelihood to the sequence. This reflects how consistent the sequence is with the patterns the model learned during masked pretraining.

Perturbation PLL is an analysis used to assess whether PLL captures the cyclic peptide sequence patterns. We compared PLL scores across groups with increasing perturbation severity: original sequences, point-mutated sequences (1 to 3 residue per sequence was randomly replaced with a different amino acid), shuffled sequences (randomly permuting all residues within a sequence), and random sequences. The analysis was performed for MC, SS, and IP sequences of Test 1 (CPSea_PDB) and for MC and SS sequences of Test 2 (CPSet and CyclicPepedia). For SS and IP, the fixed head and tail residues were kept, and only the interior positions were mutated or shuffled; for MC, all positions were eligible. Variants identical to the original sequence were discarded. PLL was normalized by sequence length for comparison across sequences of different lengths.

### Sequence Generation

CycloLM-generated sequences were produced by iterative sampling with one position at a time. The input was formatted as [CLS] followed by a cyclization-type token and a run of [MASK] tokens matching the target length. For each sequence, the order in which positions were filled was drawn at random. At each step, the amino acid at one masked position was sampled from the predicted distribution (temperature = 1) and inserted before the next position was predicted. The later positions depended on former filled the residues. Sampling was restricted to the 20 canonical amino acids by filtering logits to the amino-acid vocabulary before applying softmax. For each of the MC, SS, and IP cyclization types, 100 sequences were generated for each length of 5-16 AA.

Random baseline sequences were generated by uniformly sampling one of the 20 canonical amino acids at each position. For SS and IP, the head and tail residues were fixed to Cys and Cys for SS or Lys and Asp for IP, and only the interior positions were sampled. MC sequences were sampled at all positions. The sequences were also generated for lengths 5-16 AA with 100 sequences per length for each cyclization type.

### Structural Modeling Evaluation

MuCO [18] generates cyclic peptide conformations and refines them via energy minimization and supports all three cyclization types. Each CycloLM-generated sequence was sampled with 10 independent backbone trajectories and one side-chain trajectory per backbone. Samples were classified the cyclization type based on MuCO’s internal rule-based topology detection. A structure was considered successful when (1) the bond-distance geometry matching its assigned mode and (2) CHARMM36 potential energy below 1,000 kJ/mol. Samples did not satisfy the energy criteria were classified as failures. Potential energy was normalized by sequence length. For each sequence, the normalized potential energy was averaged over its successful structures, and sequences with no successful structure were excluded from energy comparisons. Both CycloLM-generated and random sequences were modeled with identical settings.

The WT and optimized sequences were modeled with MuCO using the same success criteria. For each sequence, 100 structures for HIV integrase inhibitor and 5,000 structures for upain-1 were modeled. The 5,000 structures came from 5 independent runs of 1,000 structures with different random seeds. Energy per AA was calculated for each successful structure.

### Sequence Optimization

CycloLM optimized sequences using iterative conditional modes (ICM). For a given sequence, a defined set of free positions was allowed to change while all other residues were kept fixed. At each step, one free position was randomly chosen and masked, and CycloLM predicted the most probable residue at that position. If this residue changed, all free positions were marked as unconfirmed; otherwise, the position was marked as confirmed. The optimization would end when all free positions predicted by CycloLM were confirmed, and therefore the sequence was considered stable. The procedure was repeated with 2,000 random seeds per target, and each seed set the order in which free positions were visited. All distinct converged sequences were taken as candidates, and the number of seeds converging to each candidate was recorded as its ICM seeds.

### Intramolecular Interactions

Residue interactions were evaluated in the peptide-protein complex in the crystal structures and within the peptide. Four types of interactions were: (1) salt bridges, (2) hydrogen bonds, (3) polar interactions, (4) non-polar interactions. Salt bridges were identified when the distance between positively charged residues’ side chain N atom and negatively charged residues’ O atom were smaller than 4 Å. Hydrogen bond was calculated the distances between donor and acceptor heavy atoms within 3.5 Å. Polar interactions were identified when the side-chain N, O, S atoms within 4 Å. The non-polar interactions were recognized when the distances of side chain C atoms were within 4 Å. Interactions of adjacent pairs were excluded.

### Statistical Analysis

MuCO-modeled structures were grouped by the presence of at least one salt bridge and without salt bridge. The potential energy per AA was compared with a two-sided Mann-Whitney U test. P values were adjusted by the Holm method within each target. Only successful structures were analyzed.

## DATA AVAILABILITY

The CycloLM source code, training and example scripts, and processed datasets are available at https://github.com/TJLiao/CycloLM under the MIT License. The pretrained model weights are archived on Zenodo (https://doi.org/10.5281/zenodo.25275237).

## ACKNOWLEDGEMENTS

The authors gratefully acknowledge the academic supports from University of Arkansas at Little Rock and National Health Research Institutes. The authors also thank the supports of computational resources from Genion Quantum Technologies for model training and data analysis. Claude (Sonnet 5.5, Anthropic) was used to assist in writing and refactoring code, including the example scripts and the cleanup of the released code repository, and to improve the grammar and clarity of the manuscript text. The authors reviewed and tested all AI-assisted code, edited all AI-assisted text, and take full responsibility for the content of the work.

