## Supplementary Information for "CycloLM: A Cyclic Peptide Language Model for Sequence Generation and Optimization"

Tsung-Jen Liao Ph.D., Email: tjliao@nhri.edu.tw

Peng Gao, Ph.D., Email: pgao1@tulane.edu

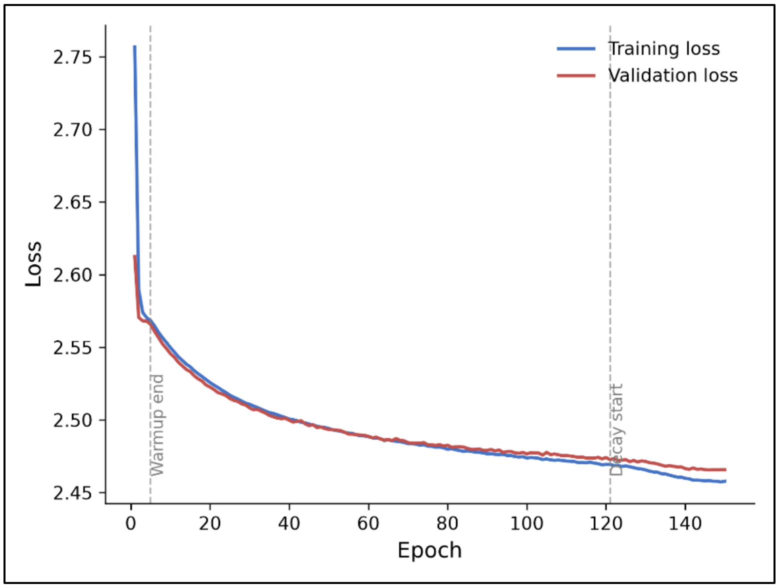


**Figure S1.** Training and validation loss of CycloLM. Dashed lines marked the end of warmup (epoch 5) and the start of decay (epoch 121). The best validation loss was 2.466 at epoch 146. The final gap between training and validation loss was 0.008.

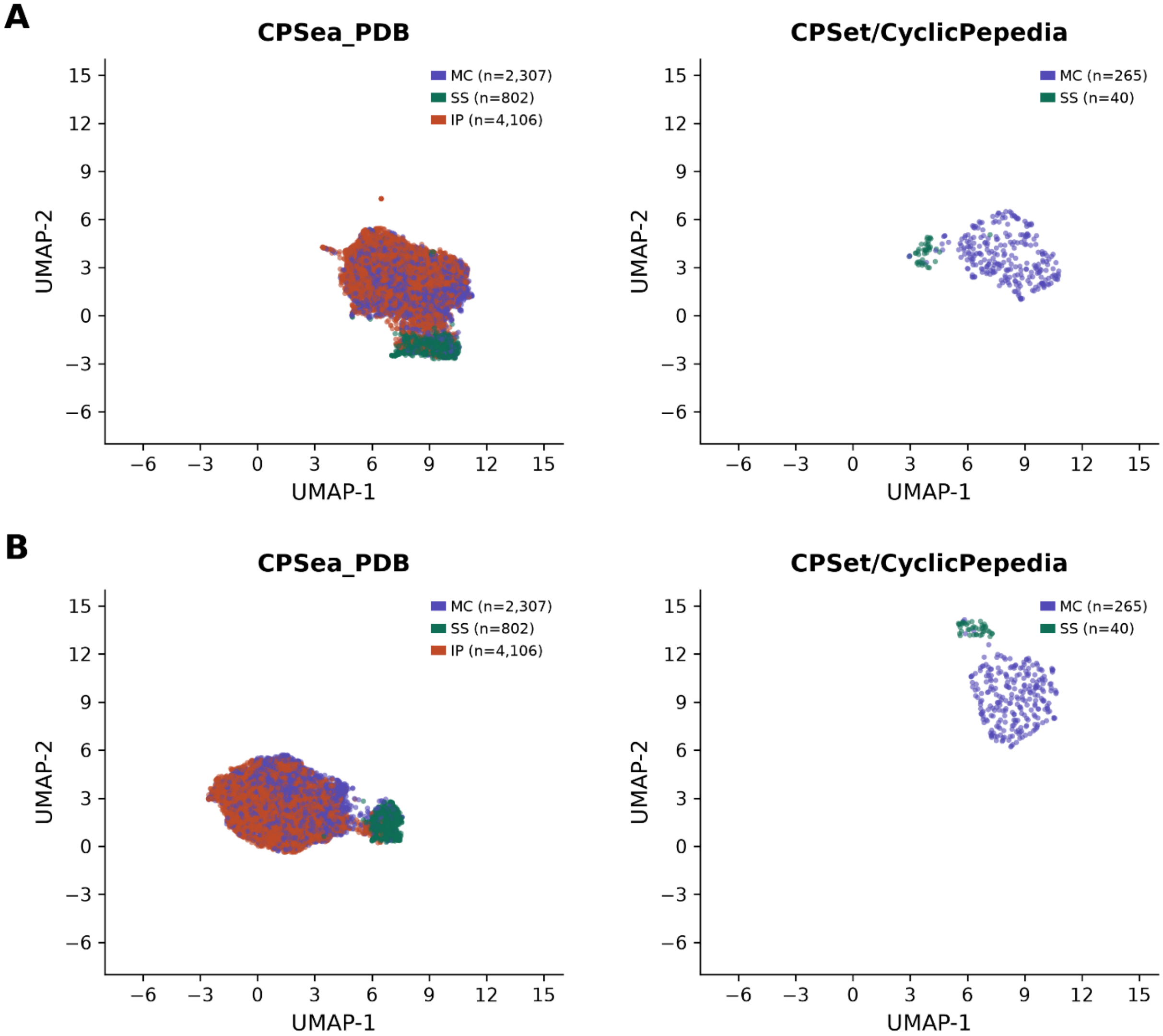


**Figure S2.** Embeddings of general-purpose protein language models. UMAP of sequence embeddings from (A) ESM2 and (B) PepBERT, mean-pooled over amino acid positions. Both models take the amino acid sequence only, without a cyclization-type input. MC, SS, and IP were colored blue, green, and red, respectively.

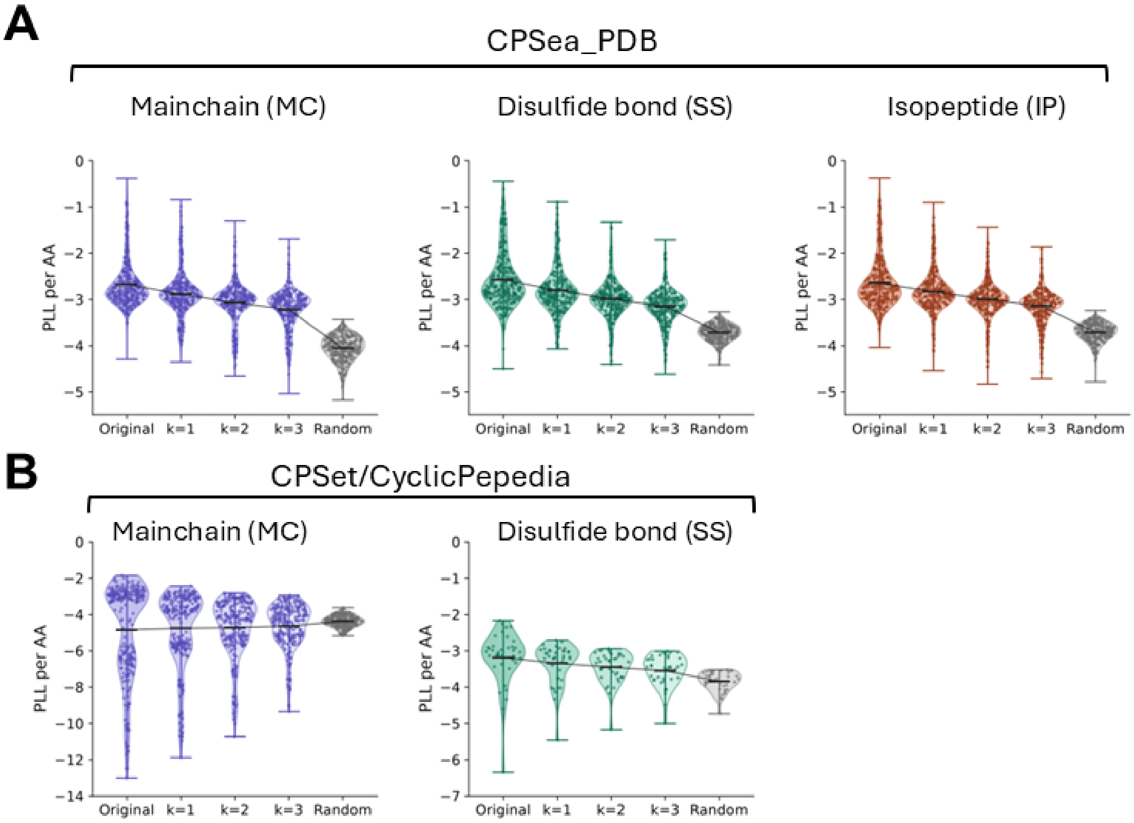


**Figure S3.** PLL of sequences with increasing numbers of point mutations. PLL per amino acid is shown for original sequences, sequences with k = 1, 2, or 3 random point mutations, and random sequences. (A) MC, SS, and IP of Test 1 (CPSea_PDB). (B) MC and SS of Test 2 (CPSet/CyclicPepedia). Horizontal bars marked the maximum, mean, and minimum. The gray line connects the means. For SS and IP, only interior positions were mutated.

Table S1. MuCO modeling success by cyclization type and sequence source.

| **Cyclization** | **Source** | **Sequences** | **Structures modeled** | **Successful structures (%)** | **Sequences with ≥1 success (%)** |
|---|---|---|---|---|---|
| MC | Generated | 1,200 | 12,000 | 11,404 (95.0) | 1,200 (100) |
| MC | Random | 1,200 | 12,000 | 11,463 (95.5) | 1,200 (100) |
| SS | Generated | 1,200 | 12,000 | 178 (1.5) | 161 (13.4) |
| SS | Random | 1,200 | 15,100 | 221 (1.5) | 180 (15.0) |
| IP | Generated | 1,200 | 12,000 | 7,306 (60.9) | 1,199 (99.9) |
| IP | Random | 1,200 | 12,000 | 7,293 (60.8) | 1,199 (99.9) |

Success was defined as a cyclized structure with the expected cyclization mode and a final energy below 1,000 kJ/mol. Each sequence was modeled with ten MuCO trajectories. The SS random group includes 50 additional trajectories for 62 sequences.

Table S2. Energy of MuCO structures with and without an intramolecular salt bridge.

| **HIV integrase inhibitor** | | | |
| --- | --- | --- | --- |
| **Sequence** | **With salt bridge** | **Without salt bridge** | **Adjusted P** |
| SLKIDNLD (WT) | −13.88 ± 3.20 (18) | −1.41 ± 4.51 (79) | $3.1 \times 10^{-9}$ |
| IFKIDNYR | −24.67 ± 3.77 (28) | −18.80 ± 4.52 (65) | $3.7 \times 10^{-7}$ |
| EGKIDNIK | −10.56 ± 5.31 (56) | −3.90 ± 5.99 (43) | $1.2 \times 10^{-6}$ |
| KYKIDNIE | −12.15 ± 3.76 (16) | −1.38 ± 6.05 (82) | $1.3 \times 10^{-7}$ |
| LGKIDNVK | −4.52 ± 3.84 (37) | 2.25 ± 3.85 (62) | $9.2 \times 10^{-10}$ |
| PYKIDNLN | −8.58 ± 4.53 (3) | 0.53 ± 4.29 (94) | NA |
| LLKIDNAK | −3.62 ± 3.75 (38) | 2.48 ± 3.76 (60) | $3.4 \times 10^{-9}$ |
| YLKIDNAS | −2.04 ± 3.52 (7) | 5.39 ± 3.80 (92) | $3.6 \times 10^{-5}$ |
| **Upain-1** | | | |
| **Sequence** | **With salt bridge** | **Without salt bridge** | **Adjusted P** |
| CSWRGLENHRMC (WT) | −36.89 ± 3.47 (13) | −31.39 ± 4.30 (37) | $7.2 \times 10^{-4}$ |
| CRWRGYENHLDC | −44.33 ± 4.52 (27) | −36.83 ± 6.12 (27) | $5.2 \times 10^{-5}$ |
| CLWRGTENHPLC | −16.00 ± 3.50 (11) | −13.24 ± 4.47 (39) | 0.058 |
| CVWRGPENHYAC | −15.25 ± 3.48 (15) | −11.71 ± 3.85 (45) | 0.003 |

Values are potential energy per residue (kJ/mol), mean ± SD (number of structures). Only successful structures were used.

P values: two-sided Mann-Whitney U tests. Holm correction was applied within each target.

NA: not tested (fewer than 5 structures in one group).
